# Grooming-entrained theta-band activity in mouse prefrontal cortex and amygdala as a sensorimotor rhythm

**DOI:** 10.64898/2026.12.07.771853

**Authors:** Tae-Ho Park, Hio-Been Han

## Abstract

Animals cope with acute stress in several ways, and theta rhythms in the prefrontal–amygdala circuit accompany coping states including freezing. Recent work shows part of this activity is paced by breathing, a bodily activity-entrained rhythm. Whether a similar body-to-brain rhythm operates during self-grooming, a coping behavior after stress, is unknown. We analyzed local field potentials (LFPs) from the medial prefrontal cortex (mPFC) and basolateral amygdala (BLA) of mice exposed to a predator-like robot; grooming was suppressed during the threat and rebounded after it with its sequence broken. During grooming, but not scratching, both regions carried a ∼5 Hz oscillation, with the mPFC leading the BLA. Grooming moved the head at the same frequency; head velocity was coherent with the LFPs of both regions and predicted the prefrontal rhythm. The grooming-related oscillation thus behaves as a sensorimotor rhythm, consistent with a theta-rhythmic clock that paces bodily movements and neural activity together.

**Highlights:**

- Acute stress event affects self-grooming behavior in mice
- Grooming, not scratching, brings ∼5 Hz activity to prefrontal cortex and amygdala
- Grooming moves the head at ∼5 Hz, coherently with the prefrontal-amygdala rhythms
- Head movement predicts prefrontal ∼5 Hz activity

## Introduction

Animals cope with stress and threat in several ways: they freeze, flee or, once the danger has passed, turn to behaviors such as self-grooming.^1–3^ In the circuit formed by the medial prefrontal cortex (mPFC) and the basolateral amygdala (BLA), theta-range oscillations accompany these states: 4 Hz oscillations synchronize the two structures during learned fear,^4^ prefrontal entrainment of amygdala activity signals safety,^5^ and the circuit switches between oscillatory regimes as mice choose between freezing and flight.^2^ Such rhythms are usually read as internally generated correlates of an affective state.

Recent work points to a bodily origin for part of this activity. The prefrontal 4 Hz rhythm of freezing follows breathing through olfactory inputs, and interfering with this route alters freezing.^6,7^ Breathing-locked field potentials occur throughout the mouse forebrain, including prefrontal cortex and amygdala,^8–14^ and theta-timescale activity is likewise locked to rhythmic acts such as whisking, stepping, wingbeats, saccades and speech.^15–20^ Theta in limbic circuits may therefore be paced, in part, by rhythms of the body.

Self-grooming is among the most frequent rodent behaviors and a prominent coping response once a stressor has passed,^1,21,22^ and it is rhythmic, made of strokes that repeat several times per second.^1^ Whether the mPFC–BLA circuit carries a rhythm during grooming, and whether that rhythm is tied to the movement itself, has not been examined.

We addressed this with a published dataset in which mice carrying a wireless headstage^23^ were exposed to a predatory robot, alone and in groups, while local field potentials (LFPs) were recorded from mPFC and BLA.^2,3^ We combined frame-by-frame labels of grooming and scratching with unsupervised kinematic motifs and network-based head tracking, and asked when grooming occurs relative to the threat, what the circuit does during grooming, and how that activity relates to the movement.

## Results

### Acute predatory threat induces post-stress grooming

Eight mice were tested in 4-min trials: a 1-min baseline, 1 min of robot attack, 1 min with a gate to a safe zone open, and 1 min without the robot (Figure 1A). On each of two days, each mouse completed four trials alone and then four in a group of eight. Three independent raters scored grooming and scratching frame by frame following the grooming analysis algorithm,^24–26^ distinguishing only fore- (rostral) and hind- (caudal) grooming and keeping each uninterrupted run as a bout (STAR Methods). Grooming (fore- and hind-grooming together) came in long bouts (256 bouts; median 4.7 s) that often followed each other closely (median interval 3.2 s), whereas scratching came in brief bouts (228 bouts; median 1.2 s; rank-sum p < 10⁻⁴⁰; Figure 1B).

**Figure 1.**
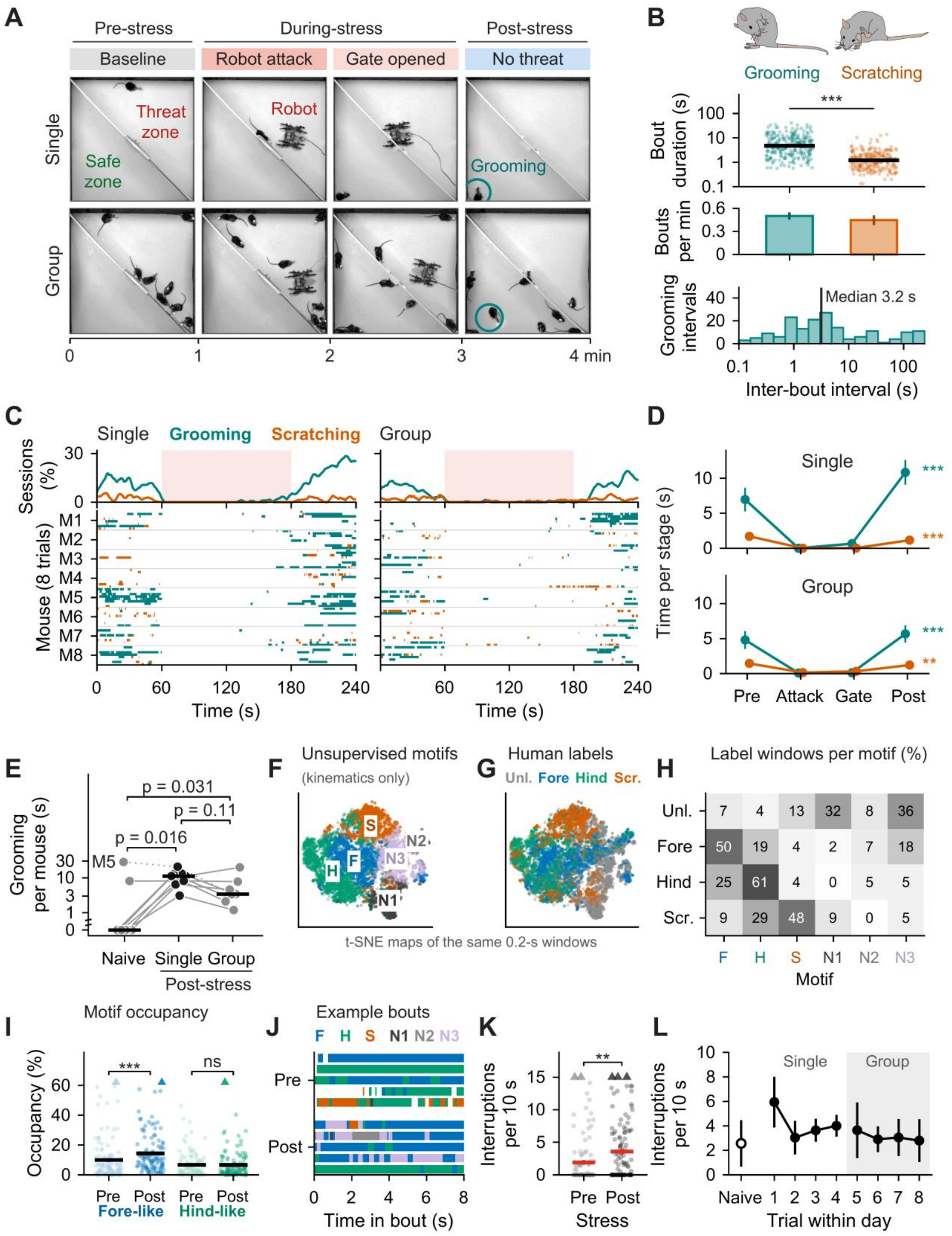
Acute threat alters self-grooming behavior. (A) Trial structure, with video frames from one single-condition and one group-condition trial; circles, mice grooming. On each of two days, each mouse completed four trials alone and then four in a group of eight. (B) Bout duration (top; dots, bouts; bars, medians; rank-sum test), bouts per minute (middle; mean ± SEM over 128 mouse-sessions) and intervals between successive grooming bouts within a session (bottom; n = 168; line, median); grooming, fore- and hind-grooming joined. (C) Percentage of sessions showing each behavior (top; 5-s moving average) and raster of all sessions (8 trials per mouse); shading, threat. (D) Time per 60-s stage (mean ± SEM, n = 64 sessions); asterisks, post-stress versus gate-opened stage. (E) Grooming per mouse in the naive minute (baseline of the first single trial) and in the post-stress minute (mean of eight trials); bars, medians without M5; dotted line, M5; signed-rank tests over the seven other mice. (F) t-SNE map of 0.2-s windows of six head and body variables (single condition; 2,432 windows per label) colored by k-means motif (labels used only to balance the sample): F, fore-like; H, hind-like; S, scratch-like; N1–N3, non-grooming. (G) The same map colored by the consensus label of three raters; Unl., unlabeled. (H) Percentage of each label’s windows in each motif. (I–L) Single and group conditions; motifs applied to group windows without refitting. (I) Occupancy of the fore-like (F) and hind-like (H) motifs in stage 1 (pre) and stage 4 (post) of the same sessions (dots, mouse-sessions, n = 112; black, mean ± SEM; triangles, values above the axis; signed-rank tests). (J) Motifs during the first 8 s of five pre-stress and five post-stress grooming bouts with interruption rates closest to the pooled rate of their condition. (K) Interruptions (passages from F or H into N1–N3 within a scored bout) per 10 s before (n = 105 bouts) and after (n = 114) the threat; red, mean ± SEM; triangles, values above 15; rank-sum test. (L) Post-stress interruption rate by trial within a day (single trials 1–4, n = 7, 15, 26 and 21 bouts; group trials 5–8, shaded, n = 13, 15, 8 and 9) and in the naive baseline (open symbol; 8 bouts from two mice); mean ± SEM. *p < 0.05, **p < 0.01, ***p < 0.001; ns, not significant.

Grooming was nearly absent while the robot was present and returned after the threat ended (Figures 1C and 1D): time spent grooming in the post-stress minute exceeded that in the gate-open minute in both conditions (single: 10.8 ± 1.8 versus 0.65 ± 0.22 s; group: 5.7 ± 1.2 versus 0.11 ± 0.05 s; signed-rank p < 10⁻⁵, n = 64 sessions each), whereas scratching stayed brief (1.2 s).

Because trials ran back to back, only the baseline of the first single trial was naive. Post-stress grooming exceeded this naive level in seven of eight mice in the single condition (10.8 versus 4.6 s; signed-rank p = 0.055) and six of eight in the group condition (p = 0.25). Without one outlying mouse (M5, 28.4 s of naive grooming) both increases were significant (p = 0.016 and 0.031, n = 7; Figure 1E). Grooming thus clearly rebounded after the threat, whereas its rise above a naive level depends on one mouse. Post-stress grooming grew over the four single trials of a day (Spearman ρ = 0.35, p = 0.0045) but not over the group trials (Figure S1A), and it was lower in groups than alone in seven of eight mice (5.7 versus 10.8 s).

### Altered behavioral repertoire in post-stress grooming

Rodent grooming normally proceeds from face to body, and under stress this cephalocaudal chain is more often broken.^1,24^ To describe the movements independently of the labels, we grouped 0.2-s windows of six head and body variables into six motifs by k-means clustering of their principal components,^27^ using the labels only to draw a sample balanced across behaviors (Figure 1F; STAR Methods). The motifs were defined in the single condition and applied unchanged to the group condition, after removing frames in which the tracked mouse touched another (30% of group frames). Motifs and labels agreed well above chance but not perfectly (balanced agreement 0.59; chance 0.25; group condition 0.50; Figures 1G and 1H): 50% of fore-grooming windows fell in one motif (fore-like), 61% of hind-grooming windows in another (hind-like), 48% of scratching windows in a third (scratch-like) and 76% of unlabeled windows in the other three (non-grooming), whereas 25% of hind-grooming windows fell in the fore-like motif. The labels followed the cephalocaudal order: of 35 episodes (bouts separated by ≤ 6 s) containing both types, 69% ended with hind-grooming (binomial p = 0.041), a fore-grooming frame preceded a hind-grooming frame with a median probability of 0.89 (p = 0.004; Figures S1B–S1D), and the first fore-grooming bout after the threat preceded the first hind-grooming bout (29 versus 38 s; p = 0.045; Figure S1E). The motifs, which separated fore- from hind-grooming less cleanly, showed the opposite tendency (median probability 0.39, p = 0.002). We therefore used the labels for the order of grooming types and the motifs only for movement within bouts.

Measured by the motifs, grooming movement became more frequent after the threat, but only its fore-like component: with every 0.2-s window of stages 1 and 4 assigned to a motif, the fore-like motif occupied 14.4 ± 1.3% of classified time after the threat against 10.0 ± 1.4% before it (n = 112 mouse-sessions; signed-rank p < 0.001), whereas the hind-like motif did not change (6.7 versus 6.7%; p = 0.77; Figure 1I). Grooming-motif occupancy followed the share of frames labeled as grooming (Spearman ρ = 0.66, p < 10⁻²⁹), and a shift toward rostral grooming has been reported in rats under high stress.^25^

Within scored grooming bouts, non-grooming motifs appeared more often after the threat (Figure 1J). Counting as an interruption each passage from a grooming motif into a non-grooming motif inside a scored bout, post-stress bouts were interrupted more often than pre-stress bouts (3.6 ± 0.5 versus 1.9 ± 0.4 per 10 s; n = 114 and 105 bouts; rank-sum p = 0.005; 53% versus 36% of bouts interrupted, Fisher p = 0.021; more often in six of eight mice; Figure 1K), mostly by brief still postures with the head close to the body (motif N3; 2.8 versus 1.0 per 10 s). The single (3.9 versus 2.2 per 10 s; p = 0.022) and group conditions (3.1 versus 1.5; p = 0.076) changed in the same direction. Bout duration did not differ (p = 0.17), and the rate did not change across the trials of a day (ρ = −0.11, p = 0.23; Figure 1L). The difference held for bouts of at least 3 or 6 s (p = 0.002 and 0.0004) and without the motif most prone to tracking errors (p = 0.001), but depended on the number of motifs (significant with six, not with four, five or seven to nine; Figure S1H). Grooming after the threat was therefore broken more often from within, as described for grooming under stress.^24,25^

### Grooming recruits a ∼5 Hz oscillation in mPFC and BLA

LFPs were available for 107 of the 128 mouse-sessions. A regular ∼5 Hz oscillation appeared in both regions at the start of grooming bouts and persisted throughout them (Figure 2A). Bout amplitude spectra, relative to unlabeled periods of the same session, peaked near 5 Hz during fore- and hind-grooming in both regions but not during scratching (Figure 2B), and onset- and offset-aligned time–frequency maps showed that the change was confined to a narrow band around 5 Hz (4–6 Hz; Figure 2C). In the mPFC, 5 Hz power rose from 0.0 dB before onset to +1.2 dB during fore-grooming and from +0.2 to +3.0 dB during hind-grooming, and fell below the unlabeled level within a second of offset. Power at 8–12 Hz fell during all three behaviors.

**Figure 2.**
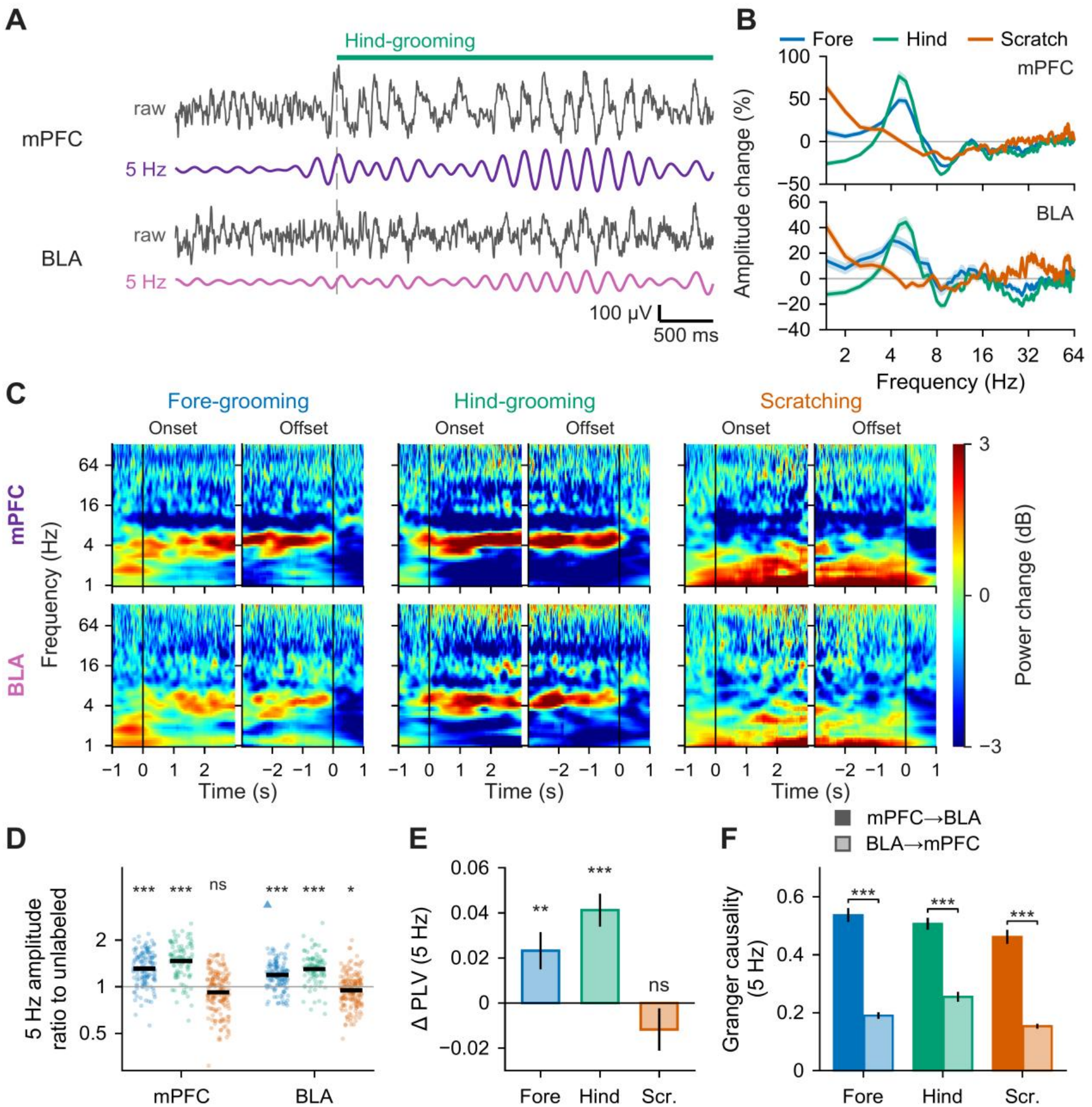
Grooming is accompanied by a ∼5 Hz oscillation in mPFC and BLA. (A) LFPs around the onset of a hind-grooming bout (bar), raw (1–100 Hz) and band-passed at 5 Hz (4–6 Hz, the band of D–F). (B) Bout amplitude spectra as percent change from unlabeled periods of the same session (mean ± SEM over bouts). (C) Power from 1 to 128 Hz (Morlet wavelets) in mPFC (top) and BLA (bottom), aligned to the onset and offset of fore-grooming, hind-grooming and scratching bouts, in dB relative to unlabeled periods (20% trimmed mean over bouts); onset maps use bouts preceded, and offset maps bouts followed, by 5 s without scored behavior (onset and offset: fore-grooming, n = 71 and 51 bouts; hind-grooming, 33 and 38; scratching, 91 and 94). (D) Ratio of bout to unlabeled 5 Hz amplitude per bout (log scale; lines, mean ± SEM of the log ratio; triangle, one bout with a ratio of 6.4). (E) Change in mPFC–BLA 5 Hz phase-locking value from unlabeled periods (mean ± SEM). (F) 5 Hz spectral Granger causality in the two directions. Signed-rank tests over bouts; *p < 0.05, **p < 0.01, ***p < 0.001; ns, not significant.

Relative to unlabeled periods, mPFC 5 Hz amplitude was 35% higher during fore-grooming (n = 137 bouts) and 50% higher during hind-grooming (n = 94; signed-rank p = 3 × 10⁻¹⁹ and 3 × 10⁻¹⁵), and BLA amplitude 23% and 32% higher (p < 10⁻¹³), whereas scratching raised neither (n = 177; mPFC −3%, p = 0.14; BLA −3%, p = 0.02; Figure 2D). Because scratching bouts were shorter, we also compared equal-length segments from inside scratching and grooming bouts of the same mouse (80 pairs; median 1.5 s): 5 Hz amplitude was higher during grooming in all eight mice (mPFC +26% versus −12% relative to unlabeled time, p = 7 × 10⁻⁷; BLA +21% versus −8%, p = 9 × 10⁻⁶), and scratching did not differ from unlabeled segments of the same length (p ≥ 0.47).

Phase synchrony between the regions rose during grooming (phase-locking value, fore: 0.719 versus 0.696, p = 0.001; hind: 0.751 versus 0.710, p = 4 × 10⁻⁷) but not during scratching (p = 0.46; Figure 2E), and this effect was absent in the length-matched segments (p ≥ 0.38). The mPFC led the BLA regardless of behavior: spectral Granger causality from mPFC to BLA exceeded the reverse during fore-grooming, hind-grooming and scratching (0.54 versus 0.19, 0.51 versus 0.26 and 0.46 versus 0.15; all p < 10⁻¹³; Figure 2F) and in unlabeled periods (0.40 versus 0.13, p = 3 × 10⁻¹⁹). What distinguished grooming was therefore the amplitude of the 5 Hz oscillation, not its direction.

### The ∼5 Hz rhythm is coupled to rhythmic head movement

If the oscillation is tied to the act of grooming, the movement should carry the same rhythm. A small convolutional network tracked the headstage LED (head velocity available in 97.9% of single-session and 97.2% of group-session frames; STAR Methods). During grooming the headstage swung back and forth along one axis, in the example with a peak-to-peak interval of 222 ± 30 ms (4.5 Hz; Figures 3A–3C), and head velocity oscillated cycle by cycle with the mPFC rhythm (Figure 3D). Fore- and hind-grooming were pooled as grooming here (each type: Figure S2). Across bouts, the head-velocity spectrum peaked near 5 Hz during grooming but not during scratching (Figure 3E): the share of 1–15 Hz head-velocity power at 5 Hz was 39.4% during grooming against 20.9% in unlabeled periods in single sessions (rank-sum p = 2 × 10⁻²⁹) and 37.2% against 20.5% in group sessions (p = 2 × 10⁻¹³), whereas scratching did not exceed unlabeled periods (p > 0.05; Figure S2B).

**Figure 3.**
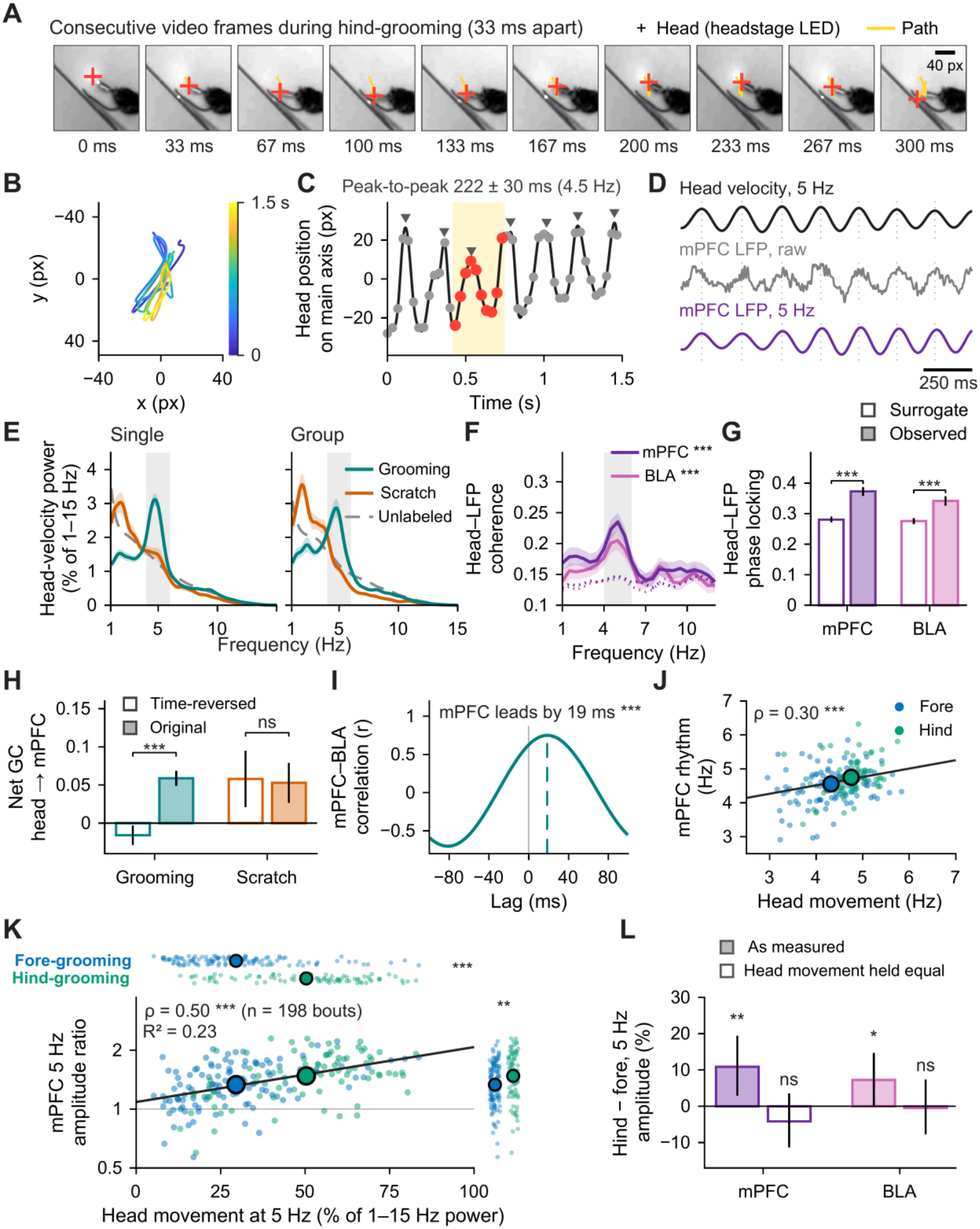
Head movement, mPFC and BLA share the grooming-related ∼5 Hz rhythm. (A) Ten consecutive video frames (33 ms apart) from one hind-grooming bout; cross, tracked headstage; yellow, its path since the first frame. (B) Head trajectory over 1.5 s of the same bout, containing the frames in A; color, time. (C) Head position along its main axis over the same 1.5 s (dots, video frames; red, the frames in A; triangles, peaks). (D) Example hind-grooming bout from a group session, with the strongest head–mPFC phase locking: head velocity along its principal axis (5 Hz band), raw mPFC LFP (1–100 Hz) and its 5 Hz component; dotted lines, head-velocity peaks. (E) Head-velocity spectra normalized to total 1–15 Hz power (mean ± SEM over bouts); dashed, unlabeled 2-s windows. (F) Coherence between head velocity and LFP during grooming (n = 173 bouts); dotted, time-shifted surrogate; asterisks, 5 Hz mean versus surrogate. (G) Phase locking between the 5 Hz phases of head movement and LFP. (H) Net 5 Hz Granger causality from head velocity to mPFC LFP (head to mPFC minus mPFC to head) for grooming and scratching (n = 48 bouts), original and with both signals time-reversed (spectra in Figures S2I and S2J). (I) Cross-correlation between the 5 Hz LFPs of mPFC and BLA during grooming (n = 218 bouts; mean ± SEM); positive lags, mPFC leading; asterisks, per-bout peak lag versus zero (each behavior in Figure S2K). (J) Centroid frequency (2–8 Hz) of excess mPFC power (bout over unlabeled spectrum) against that of head velocity, per grooming bout (n = 198; blue, fore-grooming; green, hind-grooming; large symbols, means; line, least-squares fit). (K) mPFC 5 Hz amplitude (ratio to unlabeled periods; log scale) against the share of head-velocity power at 5 Hz for each grooming bout with LFP and tracking (n = 198); line, least-squares fit; large symbols, mean ± SEM of each kind of grooming; top and right, distributions of the two measures (rank-sum tests). (L) Difference between hind- and fore-grooming in 5 Hz amplitude, as measured and with the head-movement share held equal (linear models; bars, estimate; lines, 95% confidence interval). Fore- and hind-grooming are pooled as grooming in (E)–(I); 5 Hz denotes 4–6 Hz (gray in E and F). Mean ± SEM over bouts; signed-rank tests unless noted; *p < 0.05, **p < 0.01, ***p < 0.001; ns, not significant.

For 173 grooming bouts with at least 2 s of uninterrupted tracking, coherence between head velocity and LFP peaked near 5 Hz and exceeded a time-shifted surrogate (mPFC: 0.207 versus 0.143, signed-rank p = 2 × 10⁻¹⁰; BLA: 0.188 versus 0.139, p = 2 × 10⁻⁶; Figure 3F), and the 5 Hz phase of the LFP was locked to that of the head (mPFC: 0.373 versus 0.281, p = 2 × 10⁻⁹; BLA: 0.341 versus 0.275, p = 7 × 10⁻⁵; Figure 3G). In both regions, both measures exceeded their surrogates in each of the eight mice. During scratching (n = 48 bouts) neither measure exceeded its surrogate in the mPFC (p > 0.3), and in the BLA only phase locking did (p = 0.04). Coupling was nonetheless not demonstrably specific to grooming: in equal-length segments of scratching and grooming bouts of the same mouse (41 pairs; median 2.9 s), the excess over the surrogate did not differ between the behaviors (mPFC coherence +0.085 versus +0.047, p = 0.43; other measures p ≥ 0.6). The phase offset between movement and LFP was stable within bouts but not across them (Rayleigh p = 0.41), as expected if the tracked axis of head motion differs with posture.

To ask which signal predicts the other, we fitted a bivariate autoregressive model per bout to head velocity and mPFC LFP and compared spectral Granger causality with that after reversing both signals in time, a control that preserves spectra and coherence but inverts temporal order.^28^ During grooming, head-to-mPFC influence at 5 Hz exceeded its time-reversed value (0.131 versus 0.104, p = 4 × 10⁻⁴), mPFC-to-head influence fell below it (0.072 versus 0.120, p = 9 × 10⁻⁷), and the net direction flipped sign under reversal (+0.059 versus −0.016, p = 8 × 10⁻⁶; Figures 3H and S2I), for fore- and hind-grooming alike (Figure S2H). Because a misalignment between video and LFP could by itself create an apparent lead, we tested this directly (Figure S2L). The released dataset aligns video and headstage recordings to within one video frame, the limit set by the 30 Hz frame rate;^3^ shifting the LFP against the video by up to two frames in either direction, including the direction that would remove an apparent lead of the head, left the head-to-mPFC direction above its reversed control at every shift (one frame, 33 ms: p = 2 × 10⁻⁴; two frames, 67 ms: p = 0.02; Figure S2L), with or without interpolation of head position (all p ≤ 0.02) and in six to eight of the eight mice. The direction is therefore not a product of how the two recordings were synchronized. During scratching neither direction differed from its reversed control (p > 0.4; Figure S2J). For the BLA, whose rhythm follows that of the mPFC (below), the net direction pointed the same way but was marginal (p = 0.05).

The ∼5 Hz signals of the two regions were not one signal recorded twice, and they are unlikely to arise from movement of the recording hardware. The recordings were wireless, so the grooming animal could not pull or shake a tether, a common source of movement artifacts, and volume conduction from a common source^12^ or a mechanical artifact acting on all electrodes at once would reach both sites at the same moment. Instead, the cross-correlation between the 5 Hz LFPs of mPFC and BLA during grooming peaked at +19 ms, with the mPFC leading (r = 0.75, against 0.63 at zero lag; per-bout lag +18.2 ± 0.8 ms, positive in 95% of 218 bouts, signed-rank p = 2 × 10⁻³⁴; Figure 3I), close to the 12 ms lead reported earlier for these recordings.^2^ The lead was longer during hind- than fore-grooming (+21.0 versus +16.3 ms, p = 0.003), similar during scratching (+17.5 ms; Figure S2K) and shorter in unlabeled periods (+12.3 ms). A stable inter-regional delay points to a neural signal relayed between the regions rather than a conducted field or a movement of the implant.

Finally, the movement set both the frequency and the amplitude of the rhythm from bout to bout. The centroid frequency of the mPFC activity rose with that of the head movement (Spearman ρ = 0.30, p = 2 × 10⁻⁵, n = 198; Figure 3J), and both were faster during hind- than fore-grooming (LFP 4.75 versus 4.55 Hz, p = 0.003; head 4.75 versus 4.32 Hz). Fore-grooming moved the head as much as hind-grooming (1– 15 Hz power, p = 0.43), but less of this movement fell at 5 Hz (5 Hz share: 30% versus 50%, p = 2 × 10⁻¹³; Figures 3K, top, and S2A–S2D), and mPFC 5 Hz amplitude was 11% higher during hind-grooming (95% confidence interval 3–19%, p = 0.007; BLA 7%, p = 0.04; Figure 3K, right). Across bouts, mPFC 5 Hz amplitude increased with the head-velocity power at 5 Hz (ρ = 0.50, p < 10⁻¹⁰; R² = 0.23; positive slope in six of eight mice), within fore- (ρ = 0.45) and hind-grooming (ρ = 0.41) alike, and the two kinds of grooming fell on one line (Figure 3K). BLA 5 Hz amplitude also showed this correlation (ρ = 0.34, p = 8 × 10⁻⁷; positive slope in seven of eight mice), and its centroid frequency was likewise faster during hind- than fore-grooming (4.99 versus 4.66 Hz). The stronger oscillation during hind-grooming was explained by the movement itself: once the share of head-velocity power at 5 Hz was included as a covariate, the amplitude difference between hind- and fore-grooming was no longer significant (mPFC −4%, p = 0.28; BLA −0.5%, p = 0.91; Figure 3L). Total head-velocity power did not predict the LFP (ρ = 0.09, p = 0.20) and absolute 5 Hz power did so more weakly (ρ = 0.41; Figure S2E): the ∼5 Hz amplitude followed how rhythmic the movement was rather than how much the head moved.

## Discussion

Grooming in this paradigm is a post-stress behavior: it disappears while a threat is present, returns upon its removal and, after the threat, is more often interrupted by brief still postures. The typical grooming repertoire was thus broken: bouts were interrupted about twice as often as before the threat and shifted toward rostral strokes, as reported for stressed rodents.^24,25^ During grooming, and not during the superficially similar scratching, mPFC and BLA show a narrow-band ∼5 Hz oscillation. The head moves at the same frequency, and its rhythm is coherent and phase-locked with the LFPs of both regions. Head movement precedes the mPFC signal, whereas the reverse does not hold. The BLA follows the mPFC by about 19 ms, and from bout to bout the frequency and amplitude of the oscillation in both regions follow those of the movement, which accounts for the difference between fore- and hind-grooming. That the movement clearly predicted the LFPs fits a rhythm that enters the circuit through the mPFC and reaches the BLA about 19 ms later. Our finding suggests that the grooming-related ∼5 Hz oscillation is a sensorimotor rhythm, and propose that ∼5 Hz clock paces the grooming movement and prefrontal–amygdala activity together, in response to acute threat.

Theta-timescale activity locked to a rhythmic act has been described for sniffing and whisking, stepping, wingbeats, saccades and articulation,^15–20^ and in mice the breathing rhythm reaches prefrontal cortex, hippocampus and amygdala,^8,10–13^ partly through an internal copy of the respiratory rhythm,^14^ with the 4 Hz prefrontal oscillation of freezing following breathing.^6,7^ Grooming extends this picture: it is a self-directed act rather than exploration, and its rhythm reaches a circuit studied mainly for its role in emotion. Within this circuit, the frequency of theta-range activity may follow the bodily rhythm that dominates the current behavior, about 4 Hz with breathing during freezing and about 5 Hz with the head movement of grooming, so a theta-range oscillation in the mPFC–BLA circuit need not index a particular affective state.

A brain rhythm and a bodily rhythm can come to share a frequency in different ways. A cortical rhythm may time the movement, in which case it should persist without the movement and keep its frequency when the movement changes rate, as hippocampal theta does during REM sleep^29^ and speech-motor theta does across speaking rates.^30^ Alternatively, the movement may impose its rhythm through feedback, or one clock may run the movement and the forebrain together. Our observations argue against the first: the influence of the mPFC on the movement fell below its time-reversed control, and the LFP frequency shifted with that of the movement from bout to bout. They fit the other two alike, because a clock that reaches the musculature before the forebrain would also make the movement predict the mPFC signal. We favor a single clock because grooming is rhythmic sensation as much as rhythmic movement. In mice, licking (∼6 Hz) and breathing (∼4 Hz) are phase-locked by coupled brainstem oscillators, and whisking follows breathing below 5 Hz.^31–33^ Each stroke therefore returns touch from the tongue, vibrissae and face, and each breath drives the olfactory bulb, at the pace of the generator that times the strokes. Such reafference may also explain the mPFC lead: breathing-related input enters through the olfactory bulb and drives the prefrontal LFP,^6,14^ so excitability would reach the mPFC before the BLA, a hypothesis that needs recordings of breathing. The respiratory oscillator also sends a copy of its rhythm to the forebrain,^14,15^ and grooming is organized by brainstem and basal ganglia circuits,^1^ where an oscillator of the kind proposed for 4–6 Hz parkinsonian tremor^34^ is another candidate. The decisive tests are whether the forebrain rhythm persists when the strokes are prevented and follows the stroke rate when that rate is changed.

A sensorimotor origin does not make the rhythm irrelevant to emotion. Post-stress grooming is a coping behavior,^1,21^ and here it occurred while the mPFC–BLA circuit was settling from a defensive state; a rhythm imposed by a self-directed movement on a circuit that processes threat is a candidate route by which a bodily act could influence an emotional state. Attention and the readout of working memory also fluctuate at theta rates,^35–37^ raising the possibility that bodily rhythms are reused for internal operations, which can be tested only by manipulating the movement or the rhythm.

In sum, the prefrontal–amygdala ∼5 Hz rhythm of post-threat grooming is bound to a rhythmic self-directed movement whose frequency and amplitude it follows. Together with breathing-locked activity in the same circuit, this suggests that theta-band rhythmicity in emotional circuits is set in part by the generators that pace the body’s own actions.

### Limitations of the study

Our data show that the grooming-related rhythm follows the movement, but not how it reaches the forebrain. Neither the proposed clock nor the sensory routes, breathing and orofacial touch, were recorded, so the single-clock and reafference accounts remain hypotheses. The direction of influence rests on Granger causality with a time-reversal control, which was clear only for the mPFC, and the mPFC lead over the BLA was not specific to grooming. Head–LFP coupling was modest and correlational (R² = 0.23), and the 5 Hz band (4–6 Hz) was chosen after inspecting the spectra. Because the threat was repeated at short intervals, only the first baseline was free of prior threat, which left few naive data for comparison. The post-threat rise in grooming and in interruptions was less robust than its suppression and rebound, and the fixed condition order confounds group effects with habituation. All animals were male, from a single cohort of eight mice.

## STAR★Methods

### Key resources table

| REAGENT or RESOURCE | SOURCE | IDENTIFIER |
|---|---|---|
| **Deposited data** |  |  |
| Mouse escape behavior and mPFC–BLA LFP dataset | <sup>3,38</sup> | https://doi.org/10.12751/g-node.2q1eh7 |
| **Experimental models: Organisms/strains** |  |  |
| Mouse: B6.Cg-Tg(Thy1-COP4/EYFP)18Gfng/J | The Jackson Laboratory | JAX: 007612 |
| **Software and algorithms** |  |  |
| MATLAB R2025b | MathWorks | https://www.mathworks.com |
| PyTorch | PyTorch Foundation | https://pytorch.org |
| Analysis and figure code | This paper | Provided for review; Zenodo upon publication |
| **Other** |  |  |
| CBRAIN wireless headstage | <sup>23</sup> | N/A |
| Spider robot | Academy Plastic Model Co. Ltd. | Model 18143A |

### Resource availability

#### Lead contact

Requests for further information and resources should be directed to and will be fulfilled by the lead contact, Hio-Been Han.

#### Materials availability

This study did not generate new unique reagents.

#### Data and code availability

The LFP, position and video data are publicly available at G-Node.^3,38^ All original analysis code, the behavioral labels, head positions and body-tracking results generated here are provided to the editors and reviewers with this submission and will be deposited at Zenodo and made publicly available as of the date of publication. Any additional information required to reanalyze the data reported in this paper is available from the lead contact upon request.

### Experimental model and study participant details

Eight male Thy1-ChR2-YFP mice (B6.Cg-Tg(Thy1-COP4/EYFP)18Gfng/J; The Jackson Laboratory, stock 007612), 8 weeks old and weighing more than 25 g at surgery, were used. The recordings were made for earlier studies^2,23^ and released as a public dataset;^3^ no new animal experiments were performed for the present work. After surgery the mice were housed singly under a 12-h light/dark cycle with food and water ad libitum, and experiments took place 1–8 weeks later.

### Method details

#### Surgery and electrode placement

Electrodes were implanted chronically in the right prelimbic cortex (from bregma: anteroposterior +1.7 ± 0.2 mm, mediolateral 0.4 ± 0.1 mm, depth 2.3 ± 0.2 mm) and the right basolateral amygdala (anteroposterior −1.8 ± 0.2 mm, mediolateral 2.8 ± 0.3 mm, depth 4.5 ± 0.3 mm). Placement in the BLA was checked during surgery by optical stimulation through a tungsten optrode advanced in 0.1-mm steps between 4.2 and 4.9 mm of depth; the electrode was fixed at the depth with the largest evoked potential. All placements were verified histologically after the experiments.^2,23^

#### Experimental paradigm

Mice were tested in a 60 × 60 cm arena divided diagonally into a threat zone and a safe zone by a wall with a single gated door. Each 4-min trial comprised four 60-s stages: exploration of the threat zone without danger (stage 1, baseline), attack by a hand-operated, spider-shaped robot (Academy Plastic Model, 18143A; stage 2), opening of the gate so that the animal could escape to the safe zone (stage 3), and removal of the robot with both zones accessible (stage 4). On each of two consecutive days, each mouse completed four trials alone and then four trials together with the seven other mice. Before testing, the animals were habituated to the headstage in the empty arena and to group housing.^3,23^

#### LFP and video recording

LFPs were recorded with wireless CBRAIN headstages^23^ built around a 16-channel amplifier (RHD2216, Intan Technologies), band-pass filtered between 1 Hz and 4 kHz, transmitted over Bluetooth and stored at 1,024 Hz. Video was acquired from a CMOS camera (Lt225, Teledyne Lumenera) placed 1.6 m over the arena, at 1,000 × 1,000 pixels and 30 frames per second (StreamPix 7, NorPix), under dim light at 22– 24 °C.

#### Synchronization of video and LFP

We used the alignment of the released dataset,^3^ which is based on a headstage LED that blinked when BLA 24–56 Hz power rose: the blink train detected in the video was cross-correlated with the one logged with the LFP, leaving a residual offset below one video frame. Because one frame corresponds to 60° of a 5 Hz cycle, the head–LFP Granger analysis was repeated with the LFP shifted by up to two frames in either direction (see Head–LFP coupling and Figure S2L). Mouse-sessions in which that correlation was below 0.5 are not part of the released LFP data (five single and 16 group mouse-sessions), which leaves LFPs for 59 single and 48 group mouse-sessions. Video from all 128 mouse-sessions was used for the behavioral analyses.

#### Behavioral labeling

Grooming and scratching were scored frame by frame from video by three independent raters, following the grooming analysis algorithm of Kalueff and colleagues.^24–26^ Scoring proceeded in two steps. Each rater first judged, for every frame, whether the animal was grooming or not, counting any grooming-like movement as grooming; scratching was scored in the same way. Each period of grooming was then judged again as fore-grooming (rostral; strokes of the forepaws over the face and head) or hind-grooming (caudal; grooming of the body and hind limbs). The camera viewed the arena from above and did not resolve the finer patterns of the algorithm (paw licking, nose, face and head washing, body, leg and tail or genital grooming), so only this rostral–caudal distinction was made. A second departure from the algorithm follows from the task, in which the animals faced a threat and were not left to groom undisturbed: grooming often came as short bouts in quick succession (Figure 1B), so each uninterrupted run of grooming was kept as a bout, however short, and runs separated by a pause were not joined into one bout. For the analysis of grooming sequence only, bouts separated by no more than 6 s were joined into episodes, which correspond to the bouts of the algorithm.^26^ Only frames on which at least two of the three raters agreed were labeled, and the labels were assembled into bouts. The bouts were then re-inspected on video clips (663 clips), and 63 were corrected: 49 were rejected and 14 reassigned (10 to hind-grooming and 4 to fore-grooming). Bouts shorter than 0.1 s were discarded. The labels were compared with movement motifs obtained from kinematics alone, the labels being used only to draw a sample balanced across behaviors (see below and Figures 1F–1H). The naive baseline was defined as stage 1 of the first single trial, the only period preceding any robot exposure.

#### Head tracking

Head position was estimated from the headstage in all sessions. A difference-of-Gaussians detector for the blue LED provided pseudo-labels (6,954 crops from single sessions) on which a small heat-map network in the style of U-Net^39^ was trained with augmentations that erased the LED, added decoy spots and reflections, and swapped LED color; the median error in a held-out mouse was 0.4 pixels. Each detection was refined to sub-pixel precision on the LED. In group sessions, where eight mice share the arena, the network was applied to 192-pixel crops centered on each animal’s position in the released dataset, obtained there by tracking the headstage LED,^3^ and only heat-map peaks within 40 pixels of that position were accepted, which preserved animal identity. Checked against the released positions, a tracked head lay within 10 pixels of another animal’s released position and more than 20 pixels from its own in 2.7% of group-session frames; mutual exchanges of identity made up 0.13% of frames and none lasted 1 s. Nearly all of these errors (90%) occurred when one LED was assigned to two animals whose heads were close; frames in which two tracked heads lay within 8 pixels of each other (8% of group-session frames) were excluded from the motif analysis and, together with one frame on either side (9% of group-session frames), from all analyses of head velocity; with these frames included, the head-movement results were similar. Positions were taken only from frames in which the LED was confirmed; frame-to-frame jumps of more than 40 pixels were removed and gaps of up to six frames interpolated (shape-preserving piecewise cubic interpolation; the head–LFP Granger analysis was repeated with gaps of up to two frames or none interpolated). Head velocity was obtained by central differences, was available in 97.9% of single-session and 97.2% of group-session frames and, for coupling analyses, was projected on its principal axis within each bout.

#### Body tracking and grooming kinematics

Body segmentation, kinematic variables and motifs were obtained in both conditions. The body was segmented in every frame of each scored bout and the second before and after it, and in twelve randomly placed 2-s unlabeled segments per session taken from stages 1 and 4 at least 2 s away from any scored behavior (98,200 frames in the single and 76,185 in the group condition). For each session a background image was taken as the pixel-wise 85th percentile of 40 frames spread over the session, and pixels at least 30% darker than a floor-level background were classed as mouse. After morphological opening (disk of radius 3 pixels), the largest connected region whose centroid lay within 90 pixels of the tracked headstage was taken as the body in the single condition; in the group condition, where several mice could lie near the headstage, the body was the region containing the dark pixel nearest to it (within 30 pixels). The centroid, area and fitted ellipse of the region were recorded. Frames were discarded when the region merged with the shadow of the arena divider or with another mouse (area above 1.35 times, or major axis above 1.5 times, the median of the mouse in that condition) and, in the group condition, when two mice touched or the body was otherwise misassigned: when the body was cut by the divider bar (area below 0.6 times the median), when the head lay within 8 pixels of the head of another mouse (one LED assigned to two animals), when the body region was the same as that of another mouse, or when the head lay farther than one body length from the body centroid. These criteria removed 1.7% of the segmented frames in the single condition and 30.0% in the group condition, mostly (18,884 of 22,888 frames) because the body merged with that of another mouse. Six variables were computed per frame: head–body distance (in units of the median body length of the mouse in that condition), the angle of the head relative to the long axis of the body ellipse (the 180° ambiguity of the axis was resolved by unwrapping it over time and pointing it toward the head), the logarithm of head speed and of body speed, body elongation (major over minor axis) and body area (relative to the median of the mouse in that condition). The variables were cut into windows of six frames (0.2 s) advanced by two frames, the sign of the angle was set so that its window mean was positive, and each window was written as a 36-element vector and z-scored. A window received a label when all of its frames carried the same label. Motifs were defined in the single condition and applied to the group condition without refitting: the z-scoring, the principal components and the clusters were all computed from single-condition windows. An equal number of windows per label (2,432, the number of single-condition scratching windows) was drawn at random from fore-grooming, hind-grooming, scratching and unlabeled segments. Principal components were computed from this balanced sample, and the first eight, which held 80% of the variance, were clustered with k-means (k = 6, 20 replicates); every remaining window, including all group-condition windows, was assigned to the nearest cluster centroid. The clusters holding the largest share of fore-grooming, hind-grooming and scratching windows were named fore-like, hind-like and scratch-like, in that order, and the other three were treated as non-grooming motifs, numbered by decreasing body speed (N1, locomotion with an elongated, fast-moving body; N2, head far off the body axis, which may include frames in which the direction of the axis was misassigned; N3, a still posture with the head close to the body). The number of clusters was set to six and not chosen by a fit criterion (mean silhouette 0.37 to 0.26 for k = 4 to 9); the interruption analysis was repeated for k = 4 to 9 with the same naming rule. For visualization, the eight components of the balanced sample were embedded in two dimensions with t-SNE (perplexity 50) and the map was rotated onto its principal axes. Agreement between labels and motifs was the mean, over the four labels, of the proportion of windows that fell in the corresponding motif class; it was computed in the balanced sample and, separately, over all windows of each condition. For sequence analysis, grooming bouts separated by no more than 6 s were joined into episodes. The start and end of an episode were classed by the majority of its first and last six fore- or hind-grooming frames, and the order index of an episode was the probability that a randomly chosen fore-grooming frame preceded a randomly chosen hind-grooming frame (0.5, no order; 1, strict cephalocaudal order); it was compared with 0.5 with a signed-rank test. The same measures were computed from the fore-like and hind-like motifs. An interruption was a passage from the fore-like or hind-like motif into a non-grooming motif inside a scored grooming bout, and its rate was expressed per 10 s of classified frames; passages across frames without a motif (unsegmented or excluded frames) were not counted, and bouts with fewer than six classified frames were excluded. Pre-stress refers to stage 1 and post-stress to stage 4 of the same trials, in both conditions; the naive rate (Figure 1L) comes from stage 1 of the first single trial, in which two of the eight mice groomed. Trials were numbered within each day from 1 to 4 (single) and 5 to 8 (group).

Interruption rates were compared over bouts with rank-sum tests and proportions with Fisher exact tests; the effect of condition was tested by Poisson regression of interruption counts on stage and condition, with the log of the classified duration as offset. For motif occupancy (Figure 1I), the body was also segmented in every frame of stages 1 and 4, with the same exclusions and normalizing medians; every 0.2-s window of these stages was assigned to the nearest cluster centroid, and occupancy was the percentage of the classified frames of a stage assigned to each motif, in stages with at least 10 s of classified frames. Classified frames made up a median of 94% (stage 1) and 97% (stage 4) of the frames of single sessions and 43% and 47% of those of group sessions. Stages 1 and 4 of the same session were compared with signed-rank tests. Motif definition and the analyses within bouts used only the frames described above.

#### Spectral analysis

Amplitude spectrograms used a 2-s Hann window stepped by 0.1 s. Phase-locking values and the signed phase-lag index were computed from Morlet wavelets (seven cycles) in 2-s windows; the phase difference is mPFC minus BLA. Spectral Granger causality between mPFC and BLA followed the spectral decomposition of a bivariate autoregressive model,^40^ with order 16 at 128 Hz, fitted in 2-s windows stepped by 0.5 s. Band measures were averaged over 4–6 Hz, a band centered on the ∼5 Hz peak of the bout spectra and referred to as 5 Hz. Bout values were averaged over the windows centered within the bout (the nearest window for bouts shorter than the step) and compared with the mean over unlabeled periods of stages 1 and 4 of the same session, that is, windows centered on frames without scored grooming or scratching and, in single sessions, without freezing as labeled in the released dataset.

Onset- and offset-aligned time–frequency maps (Figure 2C) were computed with Morlet wavelets (seven cycles) at 64 logarithmically spaced frequencies from 1 to 128 Hz. Power was divided by its mean over unlabeled time without freezing in stages 1 and 4 of the same session, averaged over bouts as a 20% trimmed mean and expressed in dB. Onset-aligned maps used bouts preceded by 5 s without any scored behavior and omitted time after the end of each bout; offset-aligned maps used bouts followed by 5 s without scored behavior and omitted time before the start of each bout; time points with fewer than ten bouts were not shown. Cross-correlation between mPFC and BLA (Figures 3I and S2K) was computed for each bout of at least 1 s from LFPs band-passed at 4–6 Hz with a second-order Butterworth filter applied forward and backward to the whole session, over lags of ±150 ms; the lag of the largest peak within ±100 ms (half a 5 Hz cycle) was taken as the delay, positive when the mPFC led. Two-second windows of stages 1 and 4 without scored grooming or scratching were treated in the same way and averaged per session.

#### Head–LFP coupling

Head movement and its coupling to the LFP were analyzed in the same 5 Hz band (4–6 Hz), which also contains the peak of the head-velocity spectrum during grooming (Figure 3E). Head-velocity spectra were computed for bouts of at least 1 s in 2-s Hann windows (one window spanning the bout when it was shorter than 2 s) and normalized to 1–15 Hz power; 2-s windows of stages 1 and 4 without scored grooming or scratching served as reference. In the head–LFP analyses fore- and hind-grooming bouts were pooled. For bouts with at least 2 s of uninterrupted tracking, magnitude-squared coherence between head velocity and the LFP, low-pass filtered at 13 Hz and resampled at frame times, was computed with 1-s windows, and phase locking between the 5 Hz phases of head velocity and LFP was computed over the bout; surrogates shifted the head signal circularly in time within the bout (30 shifts). Granger causality between head velocity and LFP used one bivariate model per bout (order 6 at 30 Hz); as a control both signals were reversed in time before fitting.^28^ Across bouts, the share of head-velocity power in this band, absolute power in the band and total 1–15 Hz power were related by Spearman correlation to the ratio of bout to unlabeled LFP amplitude in the same band (the bout-to-unlabeled amplitude spectrum averaged over 4–6 Hz), in all grooming bouts with both LFP and head tracking; R² is that of the least-squares line. The difference between hind- and fore-grooming was estimated with linear models of the log2 amplitude ratio on behavior type, with and without the head-movement share as a covariate. As a sensitivity analysis, the LFP and head-movement analyses were repeated over 3–7 Hz. Centroid frequencies were computed over 2–8 Hz from the head-velocity spectrum and from the excess of the bout LFP spectrum over its unlabeled reference (ratio minus one, negative values set to zero). To compare grooming and scratching at equal duration, each scratching bout of at least 1 s with LFP was paired with the grooming bout of the same mouse closest in duration among the longer ones (from the same session when possible; each grooming bout used once), and equal segments were taken from inside both behaviors: the scratching bout without 0.25 s at either end and the central part of the grooming bout. The 5 Hz amplitude of a segment was the mean Hilbert envelope of the session LFP band-passed at 4–6 Hz (second-order Butterworth filter applied forward and backward), as a log2 ratio to its mean over unlabeled frames of stages 1 and 4 at least 1 s from any scored behavior; mPFC–BLA phase locking was computed over the segment, and for each pair a segment of the same length was drawn at random from these unlabeled frames of the scratching session. For head–LFP coupling, scratching bouts with at least 2 s of uninterrupted tracking were paired in the same way, by tracked length, with grooming bouts, and coherence and phase locking were computed over the tracked scratching segment and an equal-length central part of the tracked grooming segment. To test the alignment, the low-passed LFP was resampled at frame times shifted by −2 to +2 frames in quarter-frame steps; a bout was left out at a shift that moved its LFP past the end of the recording. Per-mouse consistency was assessed from the mean of each measure per mouse.

### Quantification and statistical analysis

Statistical details, including the tests used, the value and meaning of n, and the measures of center and dispersion, are given in the Results and figure legends. Unless noted, tests are two-sided Wilcoxon signed-rank (paired) or rank-sum (unpaired) tests over bouts or sessions pooled across animals, with significance set at p < 0.05; data are reported as mean ± SEM, and correlations across bouts are Spearman rank correlations. Per-mouse comparisons with the naive baseline use signed-rank tests over animals. Cross-correlation lags were tested against zero with signed-rank tests over bouts and compared between behaviors with rank-sum tests. One mouse was set aside in the naive-baseline comparison as described in the Results. Analyses were run in MATLAB R2025b and Python (PyTorch) with custom code.

## Acknowledgments

This work was supported by the Research Program funded by the SeoulTech (Seoul National University of Science and Technology). We thank Jee Hyun Choi and the authors of the original dataset for making the recordings publicly available.

## Author contributions

Conceptualization, H.-B.H.; methodology, formal analysis and visualization, T.-H.P. and H.-B.H.; writing, T.-H.P. and H.-B.H.; supervision, H.-B.H.

## Declaration of generative AI and AI-assisted technologies

During the preparation of this work the authors used Claude (Anthropic) to assist with editing the text and optimizing analysis code. After using this tool, the authors reviewed and edited the content as needed and take full responsibility for the content of the publication.

## Supplemental information

**Figure S1.**
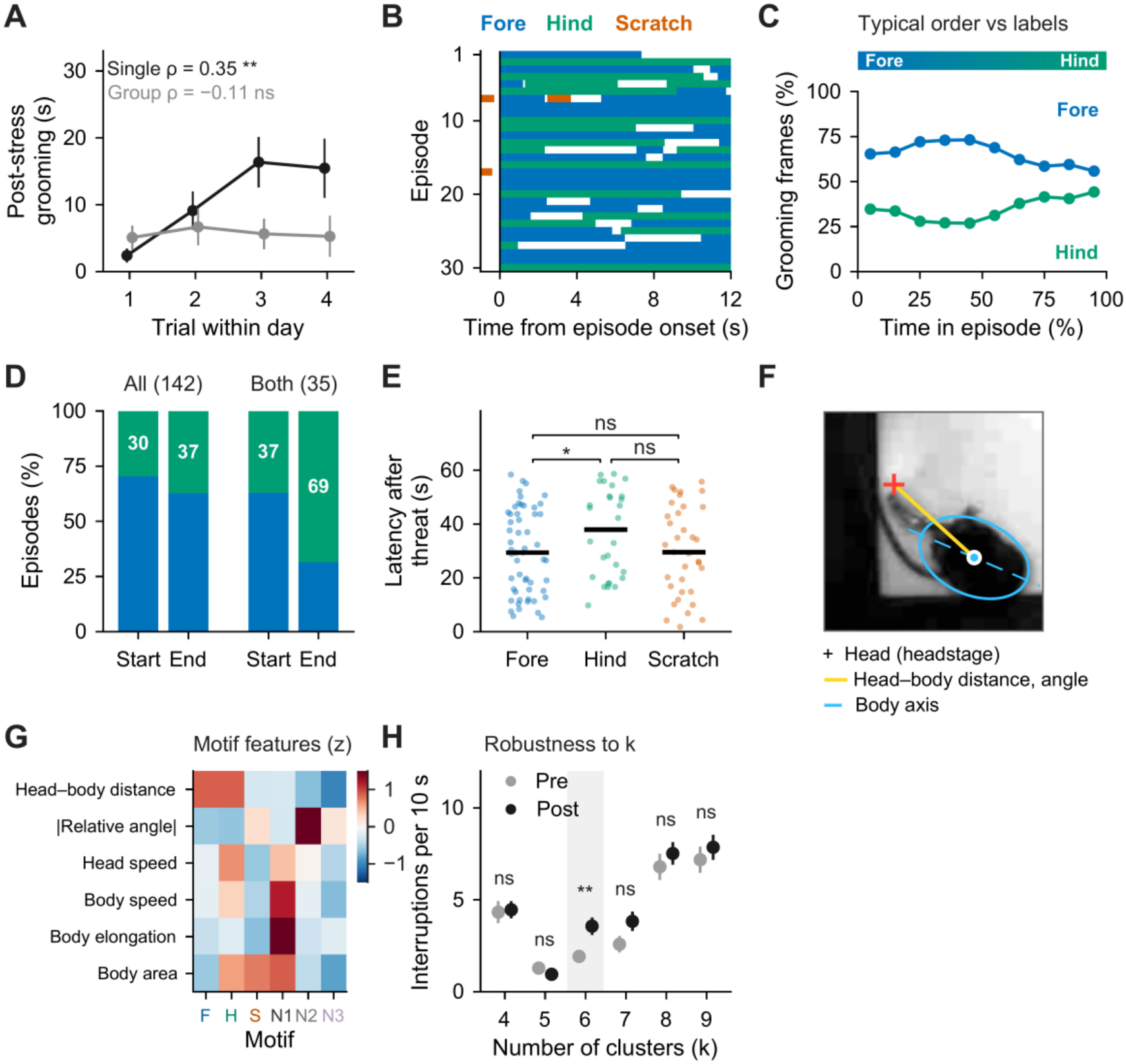
Grooming after the threat: trial order, sequence and robustness of the interruption measure. Related to Figure 1. Behaviors were scored by three independent raters, and only frames on which at least two agreed were labeled (STAR Methods). The same videos were also described by k-means clustering of 0.2-s windows of six head and body variables into six motifs (labels were used only to balance the sample across behaviors), defined in the single condition and applied to the group condition; the motifs agreed with the consensus labels well above chance (balanced agreement 0.59 in the single and 0.50 in the group condition; chance 0.25; Figures 1F–1H). Single and group conditions are pooled except in (A). (A) Post-stress grooming (fore plus hind) by trial within a day (mean ± SEM); ρ, Spearman correlation over 64 sessions per condition. (B) Scored labels of the 30 longest grooming episodes (bouts separated by ≤ 6 s), aligned to episode onset; white, unlabeled. (C) Share of fore- and hind-grooming frames across normalized episode time (108 episodes of at least 3 s); the strip above shows the typical cephalocaudal order for comparison. (D) Label at the start and end of episodes, for all episodes and for those containing both fore- and hind-grooming; numbers, percentage of hind-grooming. Of all 142 episodes, 30% began and 37% ended with hind-grooming (exact McNemar p = 0.027); of the 35 episodes containing both types, 63% began with fore-grooming and 69% ended with hind-grooming (binomial p = 0.041), and a fore-grooming frame preceded a hind-grooming frame with a median probability of 0.89 (signed-rank test against 0.5, p = 0.004). (E) Latency from threat offset to the first bout of each type, in sessions with such a bout (dots, sessions; bars, medians; rank-sum tests). (F) Landmarks on an example frame (single condition): headstage (cross), body centroid (dot), fitted body ellipse and its long axis; six variables (head–body distance and angle, head and body speed, body elongation and area) were computed per frame. (G) Mean z-score of each variable per motif: F, fore-like; H, hind-like; S, scratch-like; N1–N3, non-grooming (N1, locomotion; N2, head far off the body axis; N3, a still posture with the head close to the body). (H) Interruptions per 10 s before and after the threat (mean ± SEM over 105 and 114 bouts) with motifs defined from 4 to 9 clusters by the same naming rule; shading, the six clusters used elsewhere. Rank-sum tests in (H); *p < 0.05, **p < 0.01, ***p < 0.001; ns, not significant.

**Figure S2.**
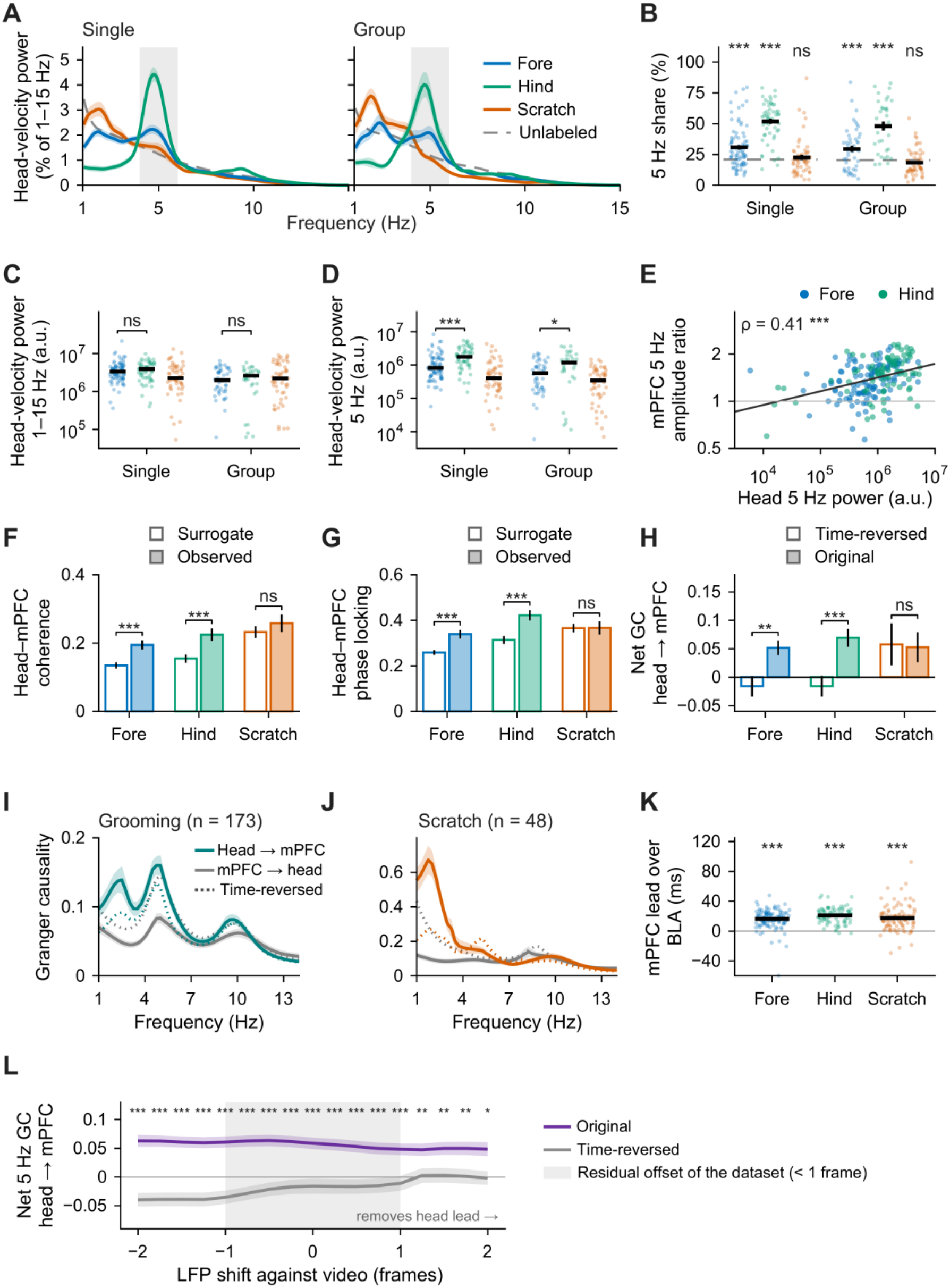
Fore- and hind-grooming analyzed separately, and the head-to-mPFC direction under shifts of video–LFP alignment. Related to Figure 3. (A) Head-velocity spectra for each behavior in single and group sessions (mean ± SEM over bouts); dashed, unlabeled windows; gray, 5 Hz band (4–6 Hz). (B) Share of head-velocity power at 5 Hz per bout (lines, mean ± SEM); dashed lines, unlabeled windows; rank-sum tests. (C and D) Absolute head-velocity power over 1–15 Hz (C) and at 5 Hz (D) per bout (log scale; bars, medians); rank-sum tests, fore- versus hind-grooming. Fore-grooming moved the head as much as hind-grooming, but less of the movement fell at 5 Hz. (E) mPFC 5 Hz amplitude per grooming bout (ratio to unlabeled periods, log scale) against absolute 5 Hz head-velocity power (n = 198 bouts; blue, fore-grooming; green, hind-grooming); line, least-squares fit; ρ, Spearman correlation. (F–H) Head–mPFC coherence (F) and phase locking (G) at 5 Hz, observed versus time-shifted surrogate, and net Granger causality from head to mPFC (H), original versus time-reversed (mean ± SEM; signed-rank tests). (I and J) Spectral Granger causality between head velocity and mPFC LFP during grooming (I; n = 173 bouts) and scratching (J; n = 48); solid, original; dotted, both signals time-reversed. (K) Lag of the peak of the mPFC–BLA 5 Hz cross-correlation per bout for each behavior (positive, mPFC leads; fore-grooming n = 129, hind-grooming n = 89, scratching n = 96); lines, mean ± SEM; signed-rank tests versus zero. (L) Net 5 Hz Granger causality from head velocity to mPFC LFP (head to mPFC minus mPFC to head) during grooming, original (purple) and with both signals time-reversed (gray), with the LFP shifted against the video by −2 to +2 frames in quarter-frame steps (1 frame = 33 ms, 60° at 5 Hz); positive shifts pair each frame with later LFP and so remove an apparent lead of the head. Shading, residual offset of the released dataset (< 1 frame); mean ± SEM over bouts (n = 173; 169 at −2 frames and 159 beyond +1 frame, where the shifted LFP of some bouts ran past the recording); asterisks, original versus reversed (signed-rank tests). *p < 0.05, **p < 0.01, ***p < 0.001; ns, not significant.

